# Native complex formation and multifunctionality of the Arabidopsis MADS transcription factor SVP and the EAR motif-containing adaptor protein ECAP

**DOI:** 10.64898/2026.12.02.770790

**Authors:** Hazel B. G. van Waijjen, Amalia Diaz-Granados, Suraj B. Jamge, Marieke Dubois, Froukje van der Wal, Qiqi Li, Delielena Poli, Miao Bai, Francesca Bellinazzo, Sjef Boeren, Dirk Inzé, Gerco C. Angenent, Richard G.H. Immink

## Abstract

SHORT VEGETATIVE PHASE (SVP) is a multifunctional MADS-domain transcription factor that plays distinct roles in different tissues and developmental phases in *Arabidopsis thaliana*. Such multifunctionality, which is a key mechanism underlying plant developmental complexity and plasticity, is underpinned by the capacity of SVP to form complexes with a wide range of proteins. Therefore, we characterised the interactome of SVP by identifying the native protein complexes formed during the vegetative and reproductive life stages of Arabidopsis. This way, we generated genuine in-planta confirmations of previously described SVP-interactors. Moreover, we identified novel non-MADS proteins interacting with SVP, including HISTONE DEACETYLASE 15 (HDA15), FORGETTER1 (FGT1), and the EAR motif-Containing Adaptor Protein (ECAP). Flowering time analyses in the corresponding mutants showed delayed flowering for *fgt1* and *ecap*, and early flowering for *hda15* compared to Col-0. Because of a previously described role as a co-transcriptional regulator and identification in the vegetative stage interactome only, *ECAP* was selected for a more in-depth analysis of biological function. We observed a delay in flowering time in the *ecap* mutant, contradicting the very early flowering of the *svp* mutant, and an intermediate, additive flowering time response in the double mutant. Investigation of the potential combined function of *SVP* an *ECAP* in the response to stable moderate drought, revealed a general drought sensitivity of the *svp* mutant, and a drought dosage-dependent function of *ECAP*. Moreover, quantification of leaf area showed opposite functions of *ECAP* and *SVP* in leaf growth. So, despite their capacity to interact, SVP and ECAP fulfil their functions in leaf growth, drought tolerance, and flowering time control largely independently. We conclude that both proteins exhibit multifunctionality, but do so in different manners: while SVP acts as a transcription factor in complex with various other MADS domain proteins and cofactors, ECAP is an adaptor protein acting as a cofactor and has a role in fine-tuning the functionality of various different transcription factor complexes.

## Introduction

Protein multifunctionality, whereby a single protein performs multiple distinct biological functions, is a key mechanism underlying plant developmental complexity and adaptability. This multifunctionality can be established by spatiotemporal expression patterns (Yaschenko et al., 2022), expression of protein isoforms (Alhabsi et al., 2025), differential protein folding, regulation of protein stability or post-translational modification (Li et al., 2025; Roy & Sadanandom, 2021; Tal et al., 2022; Zhang et al., 2023), or by different protein-protein interactions and subsequent complex formation (de Folter et al., 2005; Gregis et al., 2009; Van Mourik et al., 2023). Transcription factors (TFs) are an example of proteins that form complex networks by physically interacting with each other and with cofactors, thereby greatly increasing their molecular diversity and functionality, activating or repressing their target genes, and integrating developmental and environmental signals (Gregis et al., 2013; Reynoso et al., 2022; Strader et al., 2022). In plants, members of the MADS domain TF family regulate almost every developmental process (C. Smaczniak et al., 2012) and have also been associated with various stress responses (Liu et al., 2026). These proteins form homo- or hetero-tetramers, bind two CArG boxes on the same DNA strand, and loop the DNA to activate or repress transcription of their targets (Egea-Cortines et al., 1999; Theissen & Saedler, 2001).

*Arabidopsis thaliana* SHORT VEGETATIVE PHASE (SVP), a MADS-domain TF also known as AGAMOUS-LIKE 22 (AGL22), is a regulatory protein with numerous different biological functions and is particularly versatile in its interaction partners (de Folter et al., 2005). SVP is best known as a flowering suppressor in the ambient temperature, gibberellin, and autonomous pathways (Guo et al., 2023; Hartmann et al., 2000; Jin et al., 2024). SVP interacts, e.g., with FLC and AGL16 to directly bind the promoter of F*LOWERING LOCUS T (FT)*, and with SOC1 to suppress flowering (Li et al., 2008). Moreover, SVP binds to the FLM-β and FLM-δ isoforms to regulate ambient temperature-responsive flowering (Pose et al., 2013). In the reproductive phase, SVP affects floral meristem specification and flower organ identity (Gregis et al., 2009; Liu et al., 2009), for which it interacts with partners such as APETALA 1 (AP1), AGAMOUS (AG), AGAMOUS-LIKE 6 (AGL6) and SEPALLATA 3 (SEP3) (de Folter et al., 2005; Gregis et al., 2009). In addition, other functions of SVP in plant development have been discovered; SVP regulates leaf size via *GROWTH RESPONSE FACTORS (GRFs*) (Guo et al., 2023), promotes vascular cambium proliferation in roots (Zhang et al., 2019), functions as a multi-stress integrator in both biotic and abiotic stress responses (Liu et al., 2026), regulates age-related disease resistance via salicylic acid (SA) biosynthesis (Wilson et al., 2017), and sustains drought tolerance through abscisic acid (ABA) signalling (Bechtold et al., 2016; Guo et al., 2023; Wang et al., 2018). Taken together, SVP’s diverse intrafamilial protein interactions, combined with its spatiotemporal expression patterns, allow high functional diversity in specific target gene regulation and the orchestration of multiple biological functions. Besides the intrafamilial protein interactions, MADS-domain TFs can recruit other proteins and co-factors, fine-tuning their downstream responses (Messenguy & Dubois, 2003; C. Smaczniak et al., 2012). Already in 2003, Messenguy and Dubois summarized MADS co-factor interactions as *“In many cases, the cofactor with which MADS proteins interact specifies which genes are regulated, when they are regulated and if these genes are transcriptionally activated or repressed”* (Messenguy & Dubois, 2003) An example of non-MADS proteins specifying SVP functioning is the co-repressor complex containing LEUNIG (LUG) and SEUSS (SEU), two transcriptional co-regulators (Sridhar et al., 2004), that are essential in flower development (Gregis et al., 2009). Still, much less is known about these extrafamilial non-MADS protein interactors. In conclusion, protein complex formation is a delicate mechanism that specifies the tissue- and time-specific functions of a transcription factor.

Although targeted protein interaction research has shown a diverse intrafamilial interaction panel for (de Folter et al., 2005; Severing et al., 2012), we are far from having a comprehensive insight into SVP’s spatial and temporal in planta interactome. To determine the developmental phase-specific SVP partners, we characterized the native SVP interactome in Arabidopsis’s vegetative and reproductive life stages, identifying and classifying both known and novel SVP interactors. After confirming direct SVP interaction with the novel non-MADS protein interactors HISTONE DEACETYLASE 15 (HDA15), EAR-motif Containing Protein (ECAP), and FORGETTER1 (FGT1) by yeast-two-hybrid, we characterised the function of all three proteins in the regulation of flowering time. For the *ecap* mutant, we observed a strong delay in flowering time, contradicting the very early flowering of the *svp* mutant. Further investigation of the role of ECAP in SVP multifunctionality revealed distinct functions in flowering time control, leaf growth regulation, and drought tolerance without molecular dependency.

## Results

### Native SVP complexes in the vegetative and reproductive developmental stages

We aimed to identify in-planta SVP interactors in the vegetative and reproductive life stages of Arabidopsis, by unravelling SVP-containing native protein complexes. First, we performed a GFP-based co-immunoprecipitation (IP), followed by liquid chromatography coupled to mass spectrometry (LC-MS/MS). For this, plants stably expressing a C-terminally GFP-tagged SVP from its native promoter (pSVP::SVP-GFP) were used (Gregis et al., 2013). Plant tissue representative of the adult vegetative phase was obtained from rosette leaves of 3-week-old Arabidopsis plants. Likewise, plant tissue representative of the reproductive stage was obtained by isolating fresh inflorescence tips consisting of closed flower buds from Arabidopsis plants expressing pSVP::SVP-GFP. Upon extraction of the nuclear-enriched protein fraction, immunoprecipitation, and LC-MS/MS, three groups of enriched proteins were obtained, namely the proteins enriched exclusively in the vegetative or reproductive tissues, and the proteins found enriched in both tissues. 67 proteins were isolated and significantly enriched in SVP complexes in both life stages (Fig. 1; Suppl. Table S1). The native complexes identified for SVP in the vegetative phase only contained 45 significantly enriched proteins, whereas 14 significantly enriched proteins were isolated uniquely from inflorescence tissue (Fig. 1; Suppl. Table S1). First, to verify the validity of our approach, we examined the presence of proteins previously reported to directly interact with SVP among our candidate interactors. As expected, the vegetative-phase interactome contained the flowering regulator FLM (Pose et al., 2013). Similarly, the interactome obtained from the reproductive phase included the floral integrator SOC1, FRUITFULL (FUL), and the floral homeotic protein AP1 (de Folter et al., 2005), all together confirming part of the known MADS TF interactors of SVP.

**Fig. 1.**
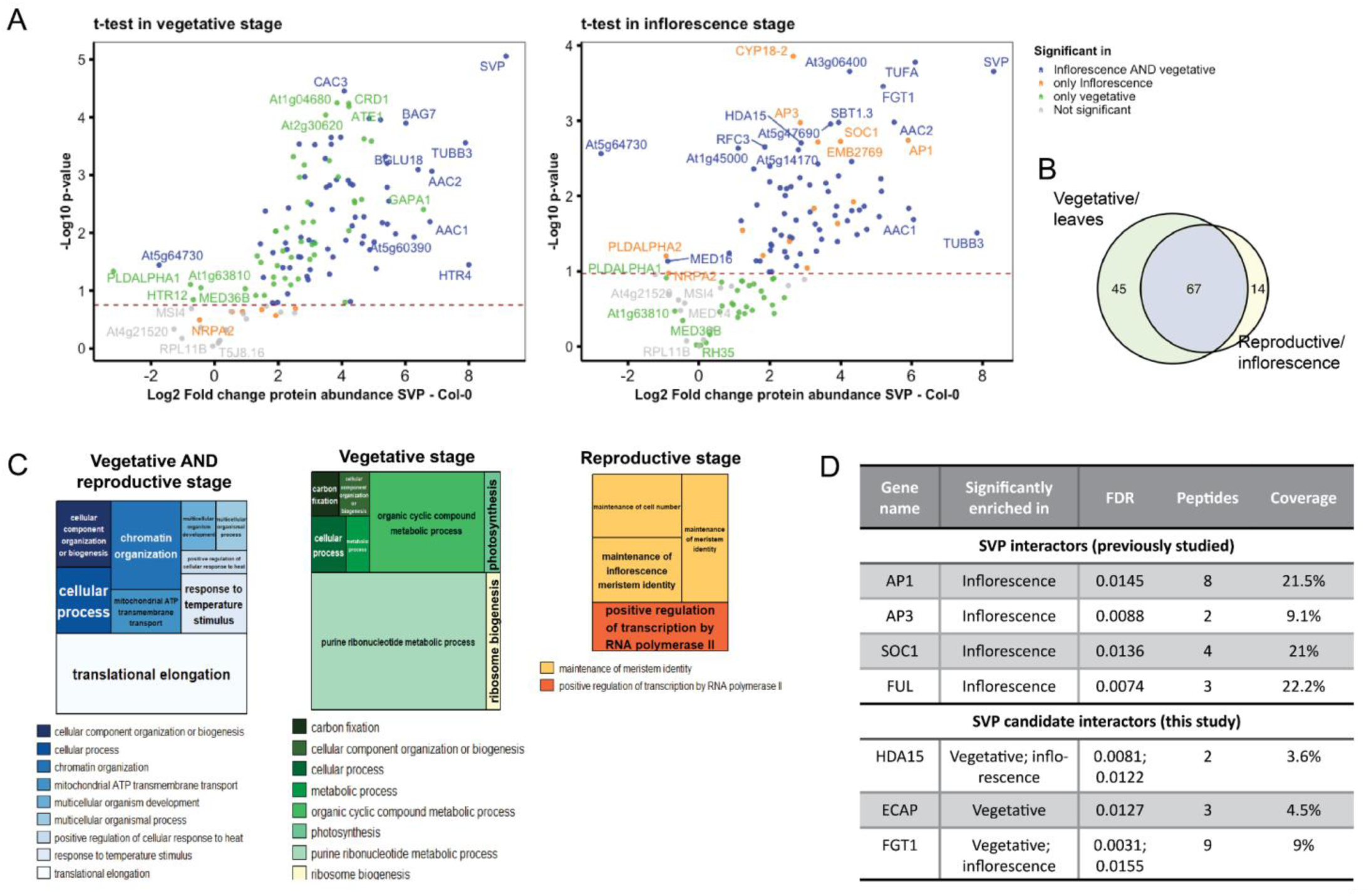
Life-stage specific native interactors of SVP. **A**) Volcano plots of the genes corresponding to proteins identified as significantly enriched in SVP-native protein complex samples of two Arabidopsis life stages. Statistical analysis was performed using the two-sample t-test option in Perseus. Green, yellow, and blue dots indicate proteins significantly enriched only in the sample from the vegetative stage, the reproductive stage, or identified as enriched in both life stages, respectively. Grey dots indicate proteins not significantly enriched. **B**) Venn diagram depicting the number of proteins enriched only in the sample from the vegetative stage, the reproductive stage, or identified as enriched in both life stages. The colors are the same as in A. **C**) Gene Ontology enrichment analysis showing GO biological process categories enriched in the vegetative stage, the reproductive stage, or in both life stages. GO enrichment was performed using the Panther-powered tool in AmiGO2, using the FDR correction for Fisher’s exact test. GO tree maps were drawn using ReViGO, with the list size set to small (0.5). **D**) A list of previously known and novel candidate interactors of SVP found in the vegetative, reproductive, or both life stages of Arabidopsis.

To establish potential regulatory roles for all the identified candidates in SVP native complexes, we performed an analysis of Gene Ontology (GO)-term enrichment (Ashburner et al., 2000; Mi et al., 2019) (Fig. 1; Suppl. Table S2). The GO enrichment analysis was complemented using the summarisation and visualization tool ReViGO (http://revigo.irb.hr/) (Supek et al., 2011). In the vegetative stage, the GO term “cellular process” has the highest number of SVP-candidate interacting proteins associated with it. Within this category, an EAR-motif Containing Protein (ECAP) is present, which has been shown to regulate anthocyanin production and ABA signalling in response to stress, and was recently identified as a co-factor in flowering time regulation (Li et al., 2020; Li, Li, et al., 2026; Zhang et al., 2026). Other enriched GO terms in the vegetative phase suggest novel functions of SVP, for example, the category “nitrogen compound metabolic process” (represented in the TreeMap by “purine-containing compound metabolic process”) (Fig. 1; Suppl. Table S2), which is outside the scope of this research, but indicates potential undescribed roles of SVP during the vegetative life stage. The GO categories uniquely enriched in the inflorescence life stage included terms related to the described roles of SVP in flower development, for instance, “stem cell population maintenance” and “positive regulation of transcription by RNA polymerase” (Fig. 1; Suppl. Table S2). Both terms are supported by the presence of MADS-domain transcription factors, such as *AP1*, *SOC1,* and *FUL.* Finally, the enriched GO categories supported by interactors common to both life stages contain terms related to known functions of SVP, such as “response to temperature stimulus” and “multicellular organism development”. Both categories are supported by proteins such as FORGETTER1 (FGT1), which interacts with histone-modifying proteins to regulate heat-stress memory (Brzezinka et al., 2016), and HISTONE DEACETYLASE 15 (HDA15), a chromatin-modifying enzyme involved in photomorphogenesis (Zhao et al., 2019) and the response to elevated ambient temperature (Shen et al., 2019). The latter was previously shown to interact with the MADS TF XAANTAL1 (XAL1), suggesting a more common role for these types of MADS TF interactions and complexes in the control of plant development (Sanjuan-Badillo et al., 2024). Other GO categories indicate undescribed roles of SVP, for instance, “mitochondrial ATP transmembrane transport” (Fig. 1; Suppl. Table S2). Taken together, these results provide several novel non-MADS candidate interactors of SVP that may play a role as co-regulators in diverse SVP functions, as well as hint at regulatory roles of SVP that have thus far not been uncovered.

### Novel identified SVP co-regulators have direct binding to SVP

To confirm and further dissect the native protein interactors we identified for SVP, we selected three non-MADS candidate interactors: FGT1, HDA15 (both interacting with SVP during the vegetative and flowering stage; Fig. 1), and ECAP (interacting specifically during vegetative stage; Fig. 1). First, investigated whether these proteins interact directly with SVP using targeted yeast two-hybrid assays. Full-length cDNA for *ECAP*, *FGT1,* and two splicing variants of *HDA15 (HDA15.1 & HDA15.2)* were cloned into vectors containing the binding domain (BD) of the GAL4 transcriptional regulator and tested against constructs expressing SVP fused to the GAL4 activation domain (AD). Yeast cultures containing SVP-AD and FGT1-BD were able to grow in interaction-selective media, indicating a direct interaction of FGT1 with SVP (Fig. 2A). Yeast containing HDA15.2-BD showed autoactivation (Fig. 2A); therefore, the interaction of HDA15 with SVP was evaluated in yeast containing SVP-BD and HDA15.1-AD or HDA15.2-AD. Consistent growth in interaction-selective media for HDA15.2 supports a direct interaction with SVP.

**Fig. 2.**
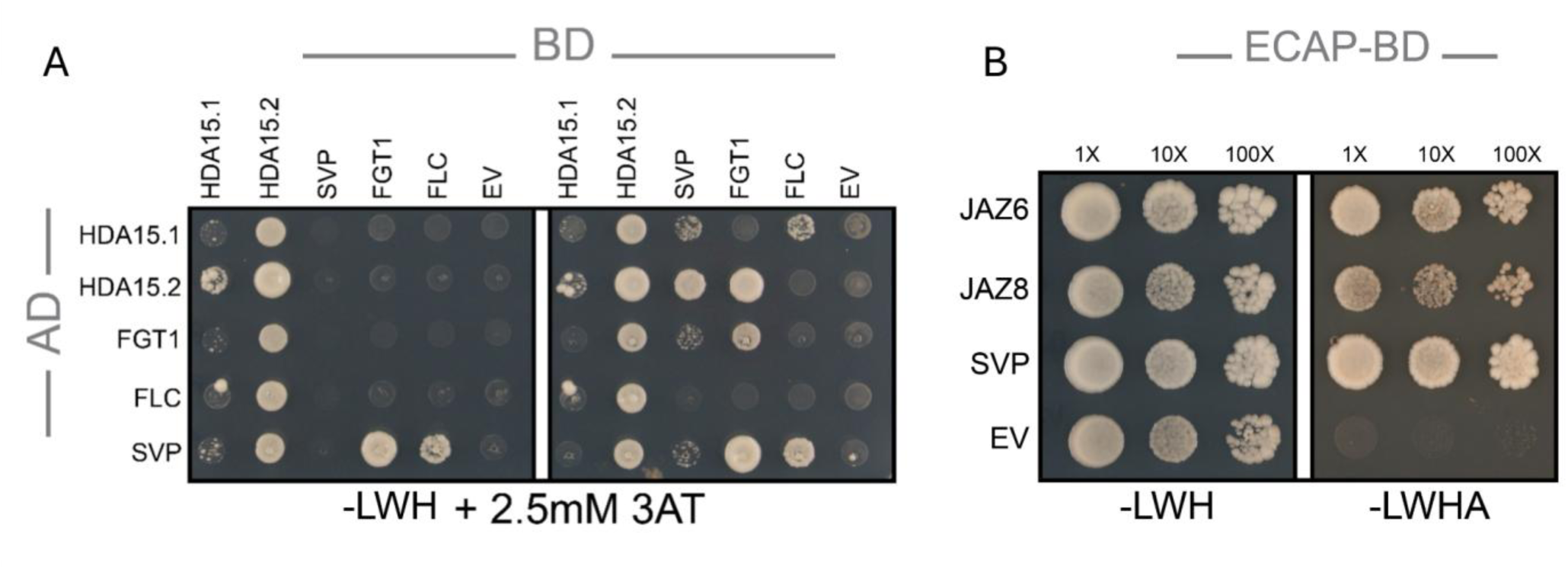
Yeast two-hybrid assay determines direct interaction with SVP. **A**) Yeast two-hybrid interactions of full-length HDA15 (two isoforms), FGT1, FLC, and SVP. pAD-GAL4-EV (empty vector) was used as a negative control. **B**) Yeast two-hybrid interactions of full-length SVP with ECAP. For ECAP, pAD-GAL4-JAZ6/JAZ8 were included as positive controls, and pAD-GAL4-EV (empty vector) was used as a negative control. ECAP Interactions were tested in quadruple drop-out medium (-LWHA). All combinations were tested with three individual transformants of each pBD-GAL4/pAD-GAL4 combination, and one representative repetition is shown.

A direct interaction between ECAP and SVP was not apparent in the yeast two-hybrid platform which utilizes separate yeast mating types to co-express two individual plant proteins in a single yeast cell. However, the previously reported direct interaction between ECAP and the transcription factors JASMONATE-ZIM DOMAIN6 (JAZ6) and JAZ8 was also not detected using this method (Li et al., 2020). Therefore, we set-out to test the proposed SVP-ECAP direct interaction using the co-transformation variant of the yeast two-hybrid. Fusions of ECAP-BD and either JAZ6, JAZ8, SVP or an empty vector control fused to the AD domain of the GAL4 transcription regulator were simultaneously co-transformed into yeast cells. Successful growth of yeast colonies on quadruple drop-out (QDO) media indicated a specific direct interaction of ECAP with its known co-factors JAZ6 and JAZ8, as well as with SVP (Fig. 2B).

Collectively, the results of the IP-MS/MS and yeast two-hybrid assays indicate that SVP has a direct and specific interaction with the nucleosome modifier FGT1, with the histone modifier HDA15.2 protein, and with the transcriptional co-regulator and adaptor protein ECAP.

### Members of SVP native protein complexes regulate flowering time in Arabidopsis

SVP is a key repressor of flowering in Arabidopsis (Hartmann et al., 2000). Since HDA15, ECAP, and FGT1 were found interacting with SVP in the vegetative phase, we hypothesized that one or more of them could be involved as co-factors in flowering time control. To assess whether *HDA15, ECAP,* and *FGT1* are flowering time regulators, we analysed the flowering time of *Arabidopsis* mutants *ecap-5* (Salk_010002), *fgt1-4* (SALK_143146)*, and hda15-t27* (Alinsug & Deocaris, 2021) under LD conditions at 21°C. The *ecap-5* and *fgt1-4* mutants showed a significant delay in flowering time as compared to the Col-0 wild type (Fig. 3A). The *hda15-t27* flowers significantly earlier, like the *svp-41* mutant (Hartmann et al., 2000), but with a less pronounced effect (Fig. 3C). This indicates that *ECAP* and *FGT1* are positive regulators of flowering time under the tested conditions and potentially act by repressing the activity of SVP in the formed protein complexes. In contrast, *HDA15* acts as a repressor of flowering and therefore might assist the SVP protein in a complex repressing flowering.

**Fig. 3.**
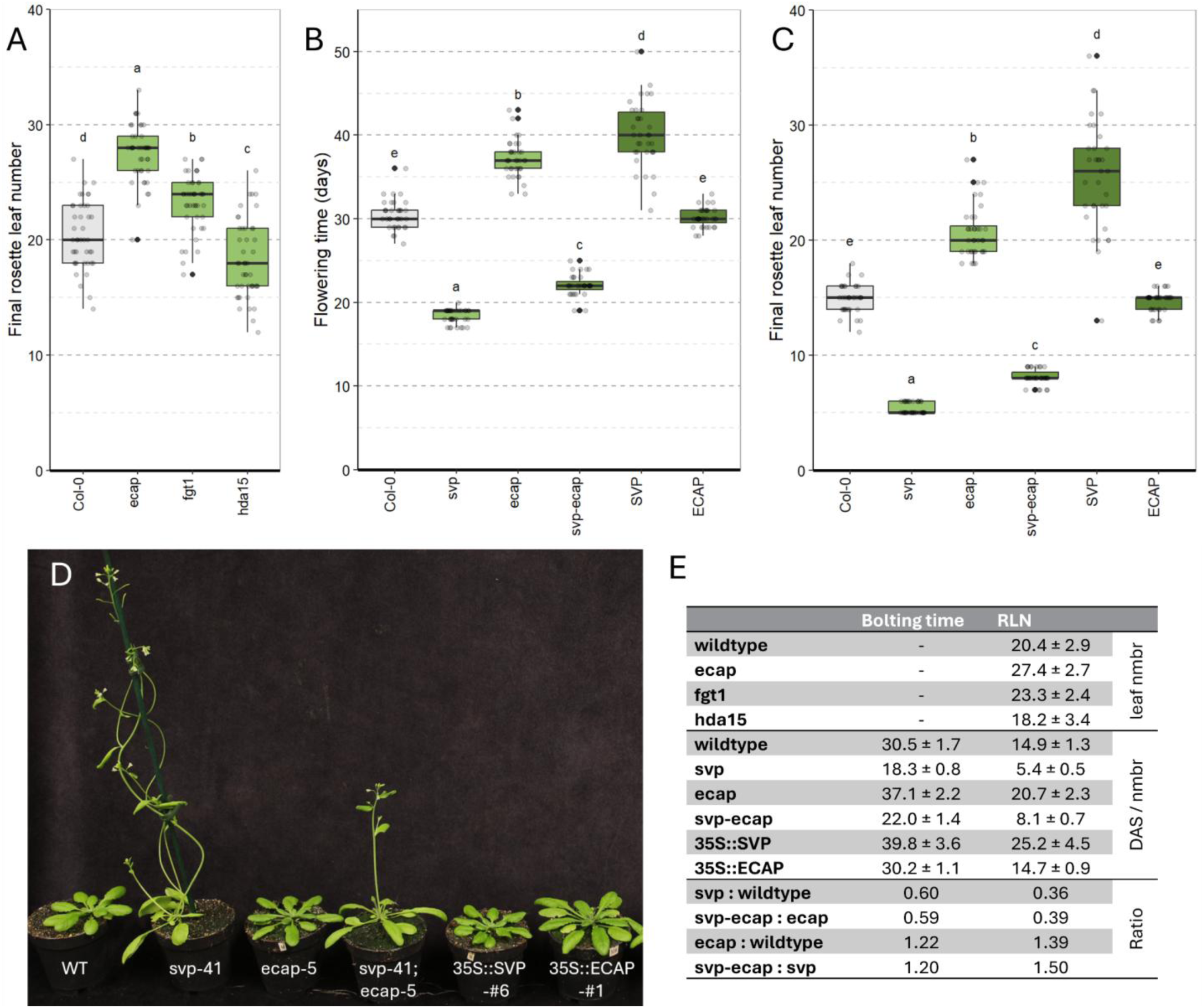
SVP-interacting proteins regulate flowering time. **A**) Final rosette leaf number at bolting in single mutant lines for three genes encoding candidate SVP-interacting proteins, *ecap-5, fgt1-5* and *hda15-t27* at 21°C in LD conditions. N = 45. **B**) Flowering time (days till bolting), **C**) final rosette leaf number, and **D**) a representative picture (day 28) of *Arabidopsis* Col-0 (wild-type), *svp-41, ecap-5, ecap-5;svp-41,* 35S::SVP-#6, and 35S::ECAP-#1, at 21°C in LD conditions. n = 33-36. Dots indicate individual plants, boxplots indicate median and interquartile range. Statistical significance was tested by pairwise Wilcoxon’s rank sum tests, and significant differences are indicated with letters. **E**) Average flowering time ± standard deviation per genotype per experiment and the flowering time ratio between *ecap* and *svp* genotypes.

With the *ecap-5* mutant displaying the strongest flowering delay and the identification of an SVP-ECAP interaction restricted to the vegetative phase of development (Fig.1; Fig. 3A), we further evaluated a potential role of ECAP in as an SVP co-regulator of flowering time. A line constitutively overexpressing *ECAP* (35S::ECAP-#1) and a line overexpressing *SVP* (35S::SVP-#6) were generated (Suppl. Fig. S2; Suppl. Table S4) and tested for their flowering time response in comparison to the single *svp* and *ecap* mutants, and the Col-0 wild type. As previously described, the *svp-41* knockout showed an extreme early flowering phenotype and low rosette leaf number compared to wild type (Fig. 3) (Hartmann et al., 2000). Oppositely, the *ecap-5* knockout and *SVP* overexpression line (35S::SVP-#6) showed a late flowering phenotype and higher rosette leaf number compared to wild type (Fig. 3). The ECAP overexpression line did not have an altered flowering time phenotype, suggesting that ECAP is not a limiting factor in Col-0.

We then proceeded with testing the genetic interaction between *SVP* and *ECAP* and created the *ecap-5;svp-41* double mutant. The *ecap-5*;*svp-41* plants flowered very early, but were significantly later-flowering than the *svp-41* single mutants (Fig. 3). Furthermore, the flowering time ratios (Fig. 3E), show that a lack of *SVP* decreases flowering time both in wild type and in the *ecap*-mutant background by 40%, while the loss of *ECAP* increases it by 20%, both in wild type and *svp*-mutant backgrounds. The same applies to rosette leaf number, which is increased/decreased by the loss of *SVP*/*ECAP* independently of its genetic background. These equal ratios reveal that *ECAP* and *SVP* function independently in flowering time regulation, with *SVP* having the major effect.

### SVP has a function in responding to moderate drought, while both SVP and ECAP affect leaf size

Our mutant analysis suggested there is not a direct role for the SVP-ECAP complex in flowering time control. Thus, we continued to investigate other possible functions of the SVP-ECAP complex during the vegetative stage of plant development. It is known that both SVP and ECAP function in plant stress responses. *SVP* has a described role in ABA signalling and drought resistance (Bechtold et al., 2016; Guo et al., 2023; Wang et al., 2018), and *ECAP* functions in jasmonate-mediated (JA) responses (Li et al., 2020), responses to salt stress (Li et al., 2022), and ABA signalling (Li, Li, et al., 2026; Li, Zhang, et al., 2026). Based on the association of both SVP and ECAP with ABA, we hypothesized that *ECAP* or the SVP-ECAP complex play a role in drought stress tolerance. First, we performed a pilot dry-out survival experiment with *svp-41*, *ecap-5* single, and the *svp-41;ecap-5* double mutant, which confirmed the known low survival of *svp-41* under severe drought (Suppl. Fig. S3) (Wang et al., 2018). The *svp-ecap* double mutant had a similar survival rate under severe drought as the *svp* single mutant (Suppl. Fig. S3). Wildtype Col-0 did not show a significant decrease in survival under drought, while the *ecap-5* single mutant did show a significant sensitivity to drought (Suppl. Fig. S3).

To accurately assess the drought response of these Arabidopsis mutant lines under stable moderate drought conditions, *svp-41* and *ecap-1* single and double mutants were grown in the automated Wiwam phenotyping system under both short-day (SD) and LD conditions, as previously described (Dubois et al., 2017). All plants were kept under well-watered conditions till nine days after sowing, after which half of the plants were not watered until a moderate drought stress level was reached. Subsequently, all pots were kept at their respective drought or control water level by automatically weighing and watering pots every day. As an indicator of drought stress, the rosette area and the size of the fourth rosette leaf were measured. This leaf develops from the shoot apical meristem close to the moment at which drought is initiated; therefore, its area can be considered a good read-out for the effect of drought on leaf development. As previously reported, *svp-41* has an increased rosette area and leaf area (Guo et al., 2023), both under long- and short-day conditions (Fig. 4). Conversely, the *ecap* mutants showed reduced rosette and leaf area under well-watered conditions compared to wild type, revealing opposite effects for the single mutants on rosette and leaf size under non-stress conditions and an intermediate effect in the *svp;ecap* double mutant (Fig. 4). In long-day, the leaf area reduction under drought is significantly higher in *svp* than in the wild type (reduction of 47% for *svp* compared to 37% for wild type) (Fig. 4B), showing an increased drought sensitivity in the *svp* mutant. Contrary, the *ecap* mutants (34%) showed a similar leaf area reduction under drought as wild type (Fig. 4B). The *svp-ecap* double mutant has similar drought sensitivity as the *svp* mutant: a leaf area reduction of 51% under moderate drought for the double mutant compared to 47% for the single *svp* mutant. Thus, *ECAP* has a clear function in regulating leaf area, also in the absence of *SVP*, but does not seem to be involved in the leaf-area reduction under moderate drought conditions at LD conditions, in contrast to *SVP*. Under SD conditions, the sensitivity to moderate drought is less pronounced (Fig 4C), and hardly any significant differences were obtained between the tested mutants in comparison to Col-0.

**Fig. 4.**
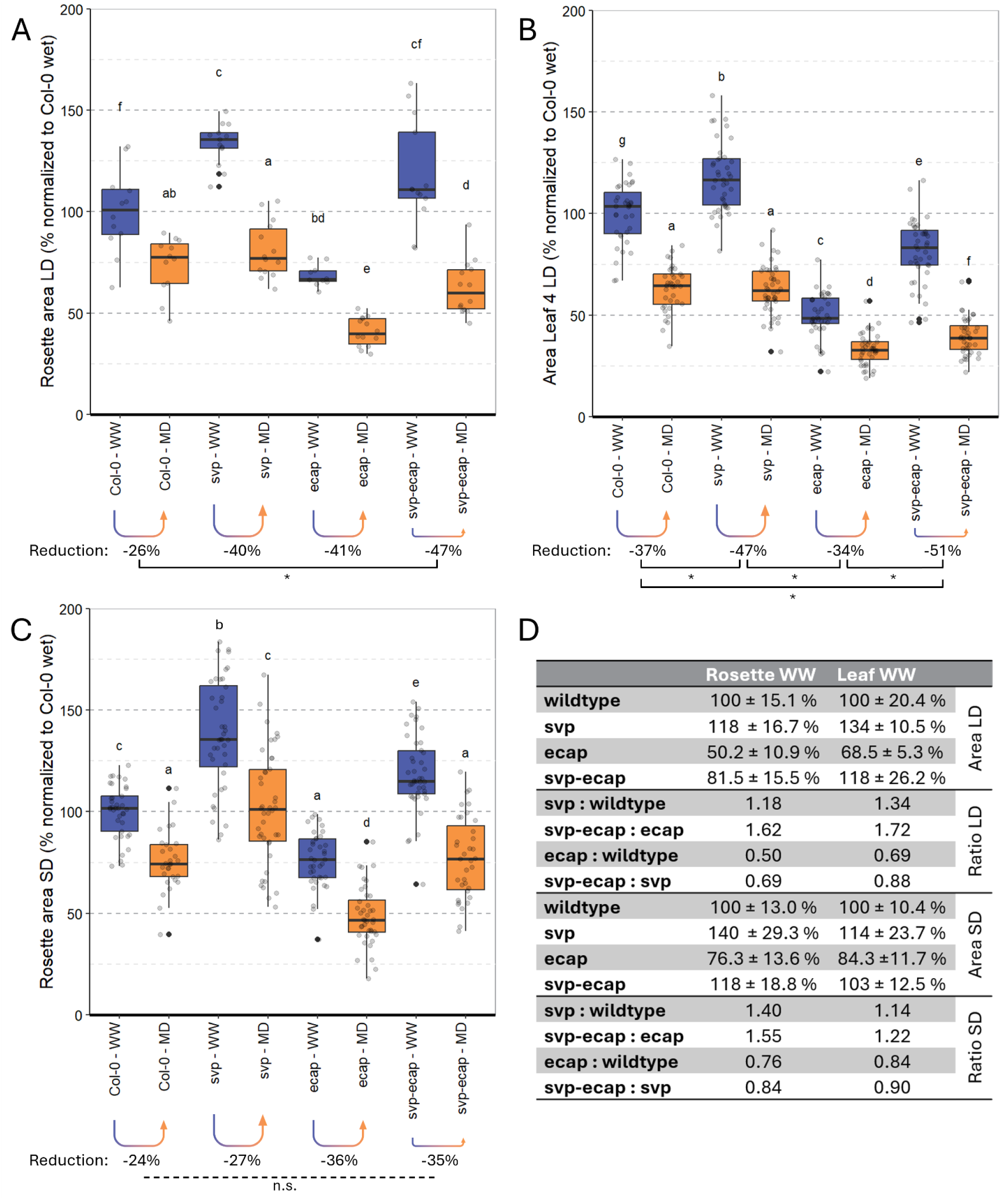
Drought reduces leaf area genotype-dependently. Wild-type Col-0, *svp-41* and *ecap-1* single and double mutants grown at 21°C either well-watered (WW, blue, 2.2g water / g dry soil) or drought-treated (MD, orange, 1.2g water / g dry soil). **A**) Final rosette area and **B**) area of leaf 4 in long-day conditions after 21 days. **C**) Final rosette area under short-day conditions after 28 days. All areas are normalised to wild-type well-watered. **B** and **C** are from three independent experimental replicates. Significant groups (p<0.05) were calculated with pairwise Wilcoxon’s rank-sum tests and indicated with small letters. Area reduction was calculated relative to the well-watered area per genotype. Differences between reductions were calculated using estimated marginal means with Tukey adjustment for multiple comparisons based on a linear model fitted to the normalised area (per genotype × treatment). **D**) Average normalised rosette and leaf area ± standard deviation under well-watered conditions and their ratios indicating genotype effects.

## Discussion

This study aimed to elucidate some of the multifunctionality of the MADS-domain transcription factor SVP, via the identification of native protein interaction partners. SVP has different functions in vegetative and reproductive tissues (Gregis et al., 2009; Guo et al., 2023; Hartmann et al., 2000; Jin et al., 2024; Liu et al., 2009). We have shown that SVP forms complexes with unique proteins in vegetative or reproductive tissue, identifying known interactors AP1, SOC1, and FUL (de Folter et al., 2005), and several novel SVP interaction partners (Fig. 1; Fig. 5). Further characterising the novel interaction partners ECAP, HDA15, and FGT1 indicated direct protein-protein interactions with SVP, while mutant analysis indicated a flowering time phenotype in the mutant lines of all three newly identified SVP partners.

**Fig. 5.**
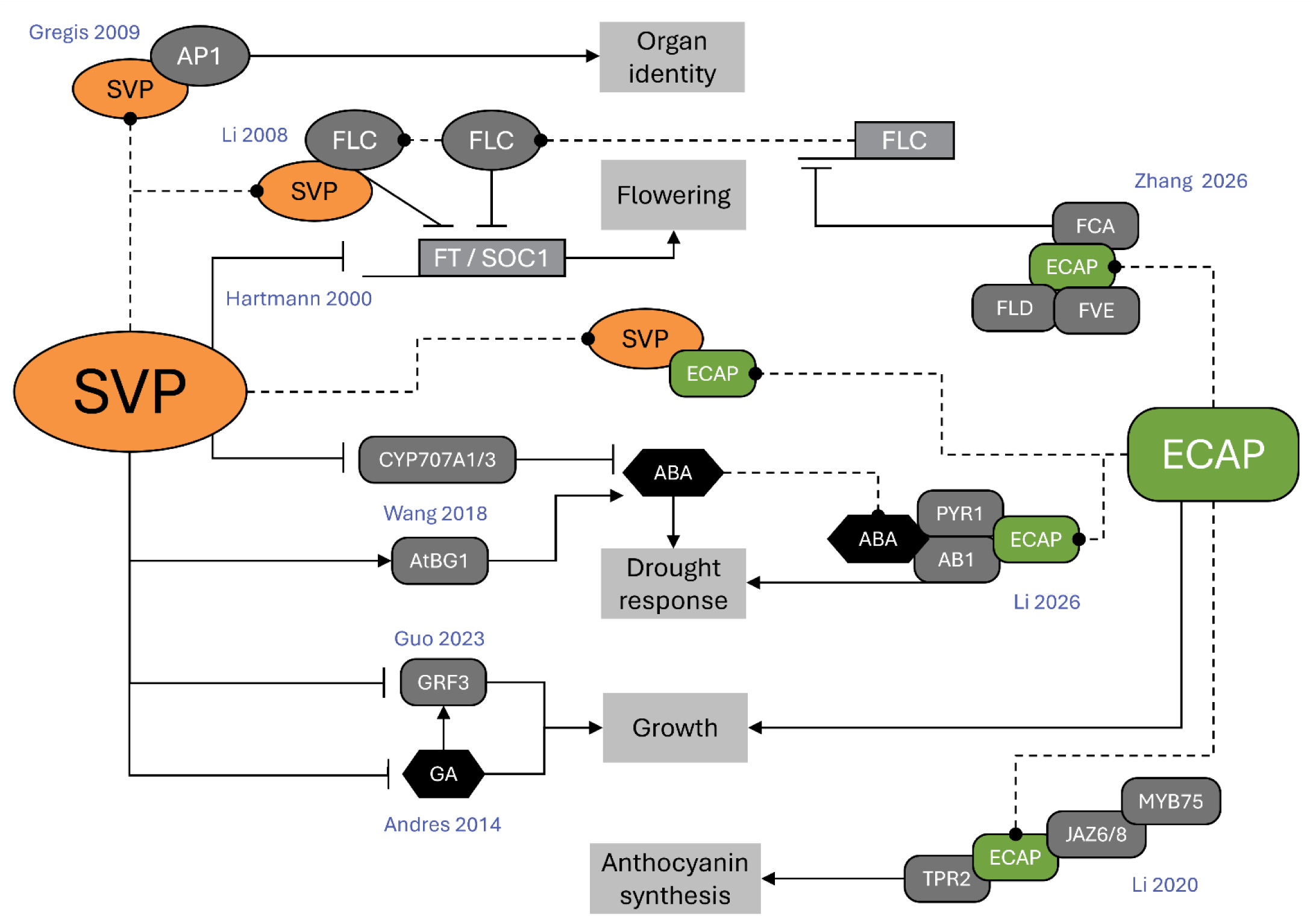
Schematic summary of SVPs and ECAPs protein complex formation and multifunctionality. SVP acts in organ identity (Gregis et al., 2009), flowering time control (Hartmann et al., 2000; Li et al., 2008), ABA production via CYP707A1/3 and AtBG1 (Wang et al., 2018), and growth via GA biosynthesis (Andres et al., 2014), and GRF3 expression (Guo et al., 2023). ECAP functions in Flowering via FLC (Zhang et al., 2026), Drought via ABA signalling (Li, Li, et al., 2026), and Antocyanin synthesis via JAZ6/8 (Li et al., 2020). Oval shapes indicate proteins, hexagons represent hormones, lined rectangles depict genes and unlined rectangles symbolize processes. Solid line represents regulation of gene expression, hormone abundance or biological process, with arrows indicating a promoting effect and T-bar blunt arrows representing an inhibition. Dashed lines indicate a physical movement or interaction of proteins.

### ECAP and SVP regulate flowering time largely independently

Mutants of *ECAP* show a clear delay in flowering time under long-day conditions, both *ecap-5* in our experiments and *ecap-1* and *ecap-2* in a recently published study (Zhang et al., 2026). Our experiments have shown that the late flowering of *ecap-5* is mostly complemented by removing *SVP* activity, as shown by the early flowering phenotype of the *svp-41;ecap-5* double mutant. However, in the absence of *SVP*, the mutation in *ECAP* is still postponing flowering, indicating that its function in flowering is at least partially SVP-independent. Recently, a clear regulatory pathway from ECAP to the floral repressor FLOWERING LOCUS C (FLC) was shown (Zhang et al., 2026). *FLC* expression is upregulated in *ecap-2,* and correspondingly, the floral promoters *FT, SOC1, AGAMOUS LIKE24 (AGL24), LEAFY (LFY),* and *AP1* are downregulated. SVP and FLC are known to physically interact and can together bind to the promoters of *FT/TSF1* and *SOC1* (Gregis et al., 2013; Lee et al., 2007; Li et al., 2008). However, SVP and FLC can also independently delay the floral transition and bind specific target loci, shown by the additional decrease in flowering time of the *flc-3;svp-41* double mutant (Lee et al., 2007; Li et al., 2008) and ChIP-seq experiments (Mateos et al., 2015). Therefore, it is possible that our *svp-41;ecap-5* double mutant flowers slightly later than the *svp* single mutant because of the *SVP*-independent floral repression mediated via *FLC*, which is upregulated in the absence of *ECAP*. Molecularly, ECAP might promote flowering via the direct regulation of both *FLC* and *SVP* expression by the ECAP-FCA-FVE complex (Lee et al., 2007; Zhang et al., 2026).

### SVP and ECAP oppositely regulate leaf size

We found that *svp-41* has notably larger leaves than wild type under well-watered conditions (Fig. 4), which has previously been noted in two other studies (Andres et al., 2014; Guo et al., 2023). Andres *et al*. 2014 showed that the GA biosynthesis gene *GA20ox2* is upregulated in the *svp-41* mutant, and that the enlarged *svp-41* rosette area is suppressed by the *ga20ox2-1* mutation (Andres et al., 2014). Later, Guo 2023 made the connection between *SVP* and *GRF3,* showing that *GRF3* is upregulated in the *svp-31* and *svp-32* knock-out lines (Guo et al., 2023), with GRF3 being able to promote the production of large leaves (Beltramino et al., 2018). They showed direct binding of SVP to the *GRF3* promoter, with probable *GRF3* suppression (Guo et al., 2023). Meanwhile, there is a well-established connection between GA and GRFs via DELLA degradation (Lantzouni et al., 2020; Sokolowska et al., 2026), potentially connecting both SVP-influenced genes. Our research confirms the enlarged leaf size of the *svp* mutant, and also revealed that the e*cap* mutant has notably smaller leaves, both under LD and SD conditions, though less pronounced in SD (Fig. 4), which was not previously quantified. The *svp-ecap* double mutant has an intermediate (but smaller-than-wildtype in LD) leaf size, suggesting that the effect of ECAP on leaf size is at least partially independent of SVP.

### SVP maintains drought tolerance under constant moderate drought

*SVP* was first described to function in drought responses as *AGL22* (Bechtold et al., 2016). Using a transcriptomic time series under increasing drought, they identified *SVP* as a key hub gene in the drought-responsive regulatory network. In accordance, they found *SVP* upregulated under drought stress (Bechtold et al., 2016; Wang et al., 2018). In 2018, Wang et al. published the ABA catabolism pathway through which SVP confers drought resistance: SVP directly upregulates *AtBG1* and downregulates *CYP707A1* and *CYP707A3,* respectively, accumulating ABA and closing stomata in response to drought stress (Wang et al., 2018). Thus, *svp* mutants are drought-sensitive because of inadequate ABA synthesis, though there is still an increase in cellular ABA content under drought stress in the *svp-32* mutant (Wang et al., 2018). Both studies applied a severe (<25% rSWC) induced drought stress by withholding water after three to five weeks under short-day conditions (Bechtold et al., 2016; Wang et al., 2018). Our results affirm the role of SVP in drought tolerance under long-day conditions with an early applied, stable moderate drought condition (55% rSWC from d9). Altogether, this underlines an early and broad function of SVP in drought tolerance.

### ECAP promotes drought survival, but does not contribute to moderate drought tolerance

Our experiments do not show a role of ECAP in maintaining leaf area under moderate drought conditions. However, in line with our survival pilot (Suppl. Fig. S3), Li *et al*. 2026 showed that *ecap* mutants have a decreased survival rate under severe drought stress (Li, Li, et al., 2026). Moreover, *ecap* mutants showed poor stomatal closure under either severe drought or ABA application, indicating ECAP’s function in ABA signalling (Li, Li, et al., 2026; Li, Zhang, et al., 2026). Indeed, under elevated ABA levels, *ECAP* is significantly upregulated, and the ECAP protein binds to the ABA receptors PYR1, PYL1, PYL3, and PYL11 (Li, Li, et al., 2026). Together with ABA, they form complexes with co-receptors ABI1 and ABI2, which block the ABI1/2 inhibition of the SnRK2s, enabling them to activate ABA-responsive genes. However, ECAP is not essential in this ABA signalling pathway, but enhances PYR1–ABA–ABI1 complex formation and directly represses the ABI1/2 activity in a dose-dependent manner (Li, Li, et al., 2026), thereby modulating ABA signalling and drought tolerance. This dose-dependent ECAP function can explain the differential drought phenotype of *ecap* mutants under severe versus moderate drought stress.

### Both SVP and ECAP are multifunctional proteins, respectively integrating or fine-tuning signalling pathways

We have identified ECAP as a new interaction partner of SVP. SVP is able to integrate signals from different signalling pathways via a wide range of interaction partners, and as such performs multiple functions. By characterizing *ecap* and *svp-ecap* mutants for multiple phenotypic traits, we have shown that, like SVP, the co-factor ECAP is multifunctional, contributing to flowering, severed drought tolerance, and leaf size regulation (Fig. 5). This multifunctionality also emerges from the literature, describing the role of ECAP in anthocyanin accumulation in response to jasmonate (JA) or salt stress (Li et al., 2020), in ABA signalling (Li, Li, et al., 2026; Li, Zhang, et al., 2026), and in the floral transition (Zhang et al., 2026). In these pathways, ECAP is a modulating protein that has a role in fine-tuning protein complex functionality. Most likely, this is also how it acts in concert with SVP. However, due to their pleiotropic functionality and the many complexes in which both proteins participate, classical genetic mutant analyses are not sufficient, and further biochemical analyses are required to obtain comprehensive insight into the plethora of biological processes in which SVP and ECAP act, possibly together.

## Materials and Methods

### Biological materials

All mutant *Arabidopsis thaliana* lines studied were made in a Columbia (Col-0) background. A previously constructed transgenic line expressing a C-terminally GFP-tagged SVP expressed under its native promoter (pSVP::SVP-GFP) was obtained and used (Gregis et al., 2013; Gregis et al., 2009). The mutant *svp-41* was first described and characterized by Hartmann et al, 2000 (Hartmann et al., 2000). The T-DNA insertional mutants *ecap-5* (SALK_010002), *fgt1-4* (SALK_143146) and *hda15-t27* (SALK_004027C) were created by Alonso et al., 2003 (Alonso et al., 2003). *hda15-t27* was previously used and characterized by Alinsug and Deocaris, 2021 and Li et al., 2014 (Alinsug & Deocaris, 2021; Li et al., 2014). The double mutant *svp-41;ecap-5* was created by crossing and subsequently confirmed by PCR-based genotyping. Knock-out lines and genotype primers are listed in Supplementary Table S3.

Overexpression lines for *ECAP* and *SVP* were made using the *CaMV35S* constitutive promoter and the full coding sequence of *ECAP* or *SVP*. For the 35S::ECAP lines, five independent lines were grown and checked for flowering time and *ECAP* expression (Suppl. Fig. S2). 35S::ECAP-#1 showed the highest *ECAP* expression and was used for further analysis. For the 35S::SVP lines, 6 independent lines were grown and checked for flowering time and *SVP* expression (Suppl. Fig. S2). 35S::SVP-#6 showed both high *SVP* expression and very late flowering, and was thus used for further analysis. Overexpression lines are listed in Supplementary Table S4.

### Growth conditions

For propagation and all experiments performed, seeds were stratified on wet filter paper at 4 °C in darkness for 3 nights before sowing. All plants were grown on soil at 21 °C, 65-70% relative humidity, with cool white light at an intensity of 100–120μmol/m^2^/s. Plants were grown either under long-day conditions (LD, 16/8h light/dark) or short-day conditions (SD, 16/8h light/dark), as specified.

### GFP-based immunoprecipitation

To identify in vivo SVP co-factors, we performed a GFP-based immunoprecipitation (IP) on plants expressing a C-terminally GFP-tagged SVP expressed under its native promoter (pSVP::SVP-GFP) (Gregis et al., 2013). The method for GFP-based IP is extensively described in Jamge et al., 2017 (Jamge et al., 2017). Here in short:

#### Tissue collection

Vegetative tissue was collected from three-week-old pSVP::SVP-GFP and wild-type control plants grown under short-day conditions (8/16h light/dark). 2g rosette leaves were collected per sample and frozen in liquid nitrogen. For reproductive tissue, at least 0.5g inflorescence tips consisting of closed flower buds were used per sample.

#### Nuclei enrichment & protein isolation

To attain nuclear proteins, nuclei were extracted from finely ground deep frozen samples, using cold isolation buffer [0.1M NaCl, 10mM Na_3_PO_4_ (pH7.0), 1M 2-methyl 2,4-pentanediol, including 2-mercaptoethanol and protease inhibitor] and a 55μm nylon mesh on ice, Nuclei were collected by centrifuging filtered samples on 4°C and washing 5 times with washing buffer [0.1M NaCl, 10mM Na_3_PO_4_ (pH7.0), 10mM MgCl_2_, 1M 2-methyl 2,4-pentanediol, 0.5% Tritin X-100, including 2-mercaptoethanol and protease inhibitor]. Isolated nuclei were transferred to lysis buffer [1% Triton X-100, 50 mM Tris-HCl (pH 8.0), including protease inhibitor and benzonase to remove DNA and RNA] and sonicated to obtain the soluble protein extract. Extracts were checked using Western blot.

#### IP & protein elution

GFP-bound protein complexes were immunoprecipitated using μMACs^TM^ GFP Isolation kit (Miltenyi Biotech). Protein extract was mixed with anti-GFP microbeads and loaded onto a calibrated μColumn. The immobilized beads were washed with μMACS lysis buffer [1% Triton X-100, 50 mM Tris-HCl (pH 8.0)] and μMACS wash buffer [20 mM Tris-HCl (pH 7.5)]. Protein-bound beads were released from the μColumn by adding 8 M urea solution.

#### Protein digestion & desalting

Precipitated protein complexes were digested for further analysis using 2.25mM DTT, 5mM iodoacetamide, and 1.5μg trypsin in 2 M urea, 37.5 mM ammonium bicarbonate solution. Salts and urea were removed from the digested proteins using the MultiScreen Vacuum Manifold system (Millipore) combined with a 96-well Oasis HLB μElution plate. After adding formic acid to the samples (final concentration 10%v/v), the samples were added to an acetonitrile-equilibrated and formic acid-washed μElution plate. Samples were washed in 10% formic acid, eluted with 50% acetonitrile/50% 10% formic acid in water, transferred, and dried using a SpeedVac.

#### LC-MS/MS & data analysis

The cleaned and dried peptides were analysed by liquid chromatography coupled to mass spectrometry (LC-MS/MS). For separation, peptides were dissolved in 0.1% formic acid and run over a 50mm column of C18 particles in a nanoLC setup. Thereafter, peptides were eluted onto an analytical column with an acetonitrile gradient with a Proxeon EASY nanoLC II. Peptides were identified by an LTQ-Orbitrap XL (Jamge et al., 2017; Wendrich et al., 2016). The raw LC-MS/MS data were analysed using MaxQuant software (Cox & Mann, 2008; Cezary Smaczniak et al., 2012). The statistical analysis was performed with Perseus, including data filtering, data imputation, and data normalization (Jamge et al., 2017; Tyanova et al., 2016), with which contaminants were filtered out (e.g., GFP and trypsin). Wild-type samples were used as a control to calculate the SVP-bound protein enrichment.

### Gene Ontology

Gene Ontology (GO)-term enrichment was performed as described in (Ashburner et al., 2000; Mi et al., 2019) using the summarisation and visualization tool ReViGO (http://revigo.irb.hr/) (Supek et al., 2011).

### Yeast two-hybrid

To determine direct protein interactions*, a yeast* two-hybrid assay was performed. The GAL4 activation domain (AD) was fused to the full-length coding sequence of either *SVP, FLC,* or *FGT1* in the pDEST22 vector. Full-length *ECAP*, *FGT1, HDA15, FLC,* and *SVP* were cloned into vectors containing the binding domain (BD) of the GAL4 transcriptional regulator in the pDEST32 vector. All vectors were transformed into yeast strain PJ69, and the ECAP and SVP constructs were also transformed into AH109. For *HDA15*, two splicing variants were obtained and cloned. As a positive control for *ECAP* binding, the known *ECAP* interactors *JAZ6* and *JAZ8* (Li et al., 2020) were fused to the GAL4-AD. An empty pDEST32 vector was used as a negative control. Interactions were screened on quadruple drop-out (QDO) selection plates containing SD/–Leu/–Trp/–His/–Ade (-LWHA) medium. Due to autoactivation of the HDA15.2-BD, HDA15 interactions were tested using SVP-BD and HDA15.1-AD or HDA15.2-AD on triple drop-out (TDO) selective media containing SD/–Leu/–Trp/–His (-LWH) supplemented with different concentrations of 3-Amino-1,2,4-Triazol (3AT).

### Flowering time assay

To quantify flowering time, plants were grown under standard LD conditions. Days till bolting were scored when the inflorescence reached 1 cm, and total rosette leaves were counted simultaneously.

### Drought assays

Six drought experiments were performed for *svp-41*, *ecap-5* and the svp-41;*ecap-5* double mutant on the WIWAM platform (www.wiwam.be), three under standard long-day (LD) conditions and three under short-day (SD). Pots contained 80-90 g Saniflor compost and were weighed on the first day of the experiment, before watering. For seed germination, the soil surface was humidified with 17ml of water. Upon germination, from 4 days after stratification (DAS) on, all pots were watered daily to maintain a well-watered regime 2.2 g water/ g dry soil (corresponding to a relative soil water content of 69%), until 9 DAS. Subsequently, from 10 DAS on, half of the pots were kept under a well-watered treatment, while the other half was dried out until a moderate drought level of 1.2 g water/ g dry soil (relative soil water content of 55%) was reached, and further watered to maintain this level until the end of the experiment. Pots were watered daily, imaged, and randomized. Images were used to calculate projected rosette area, which was complemented with manual leaf #4 area measurements. Destructive leaf area measurements were performed by cutting the leaf, flattening it on a Petri plate with solid medium, photographing the plate, and calculating leaf area with ImageJ (Dubois et al., 2017). Per biological replicate, 14 plants (1 plant/pot) were used per genotype and per treatment.

## Supporting information

Supplemental table 1 - GO analysis

Supplementary table 2 - AmiGO2 GO enrichment

## Acknowledgements

All contributing researchers are listed as author.

## Author contributions

HvW, AD-G, and SBJ wrote the paper; HvW, AD-G, SBJ, MD, FB, SB, DI, GCA and RGHI contributed to the design of the research; HvW, AD-G, SBJ, MD, FvdW, MB, DP, and FB performed mutant analyses and phenotyping; AD-G, SBJ, FvdW, QL, DP, performed protein interaction analyses; HvW, AD-G, SBJ, MD, DP, FB, and SB, analyzed the data; DI, GCA, and RGHI supervised the research.

## Supplementals

**Table S1.** “Supplemental table 1 - GO analysis.xlsx”

**Table S2.** “Supplementary table 2_AmiGO2 GO enrichment”

**Table S3.**
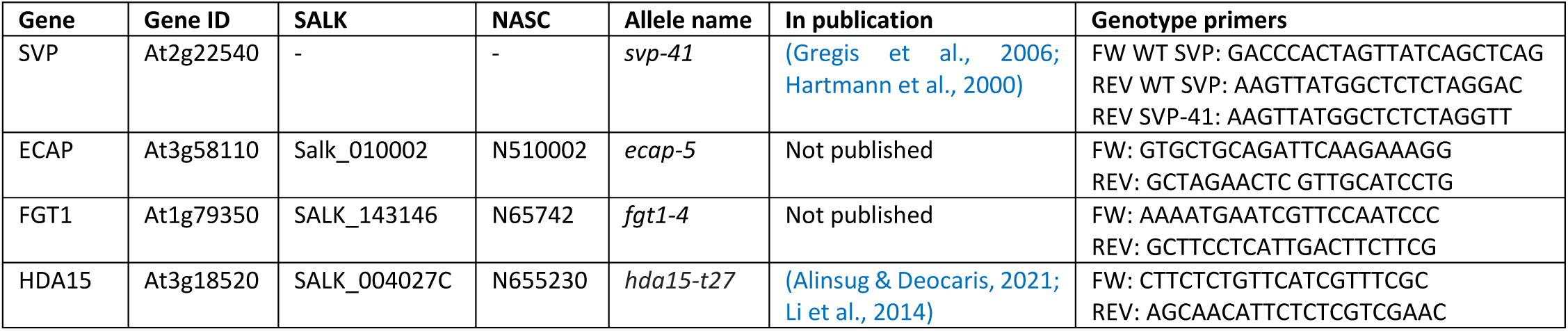
Knock-out mutant lines.

**Table S4.**
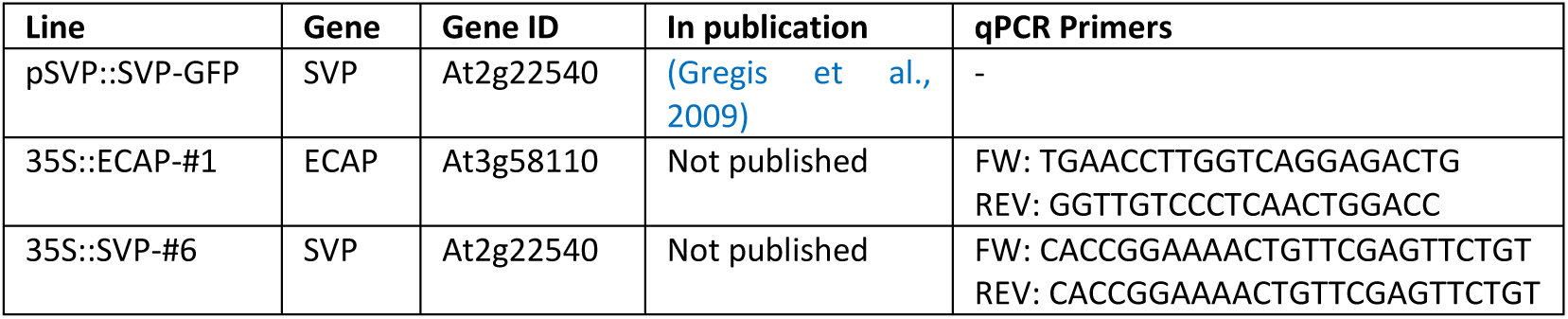
Construct lines.

**Supplemental Fig. 1.**
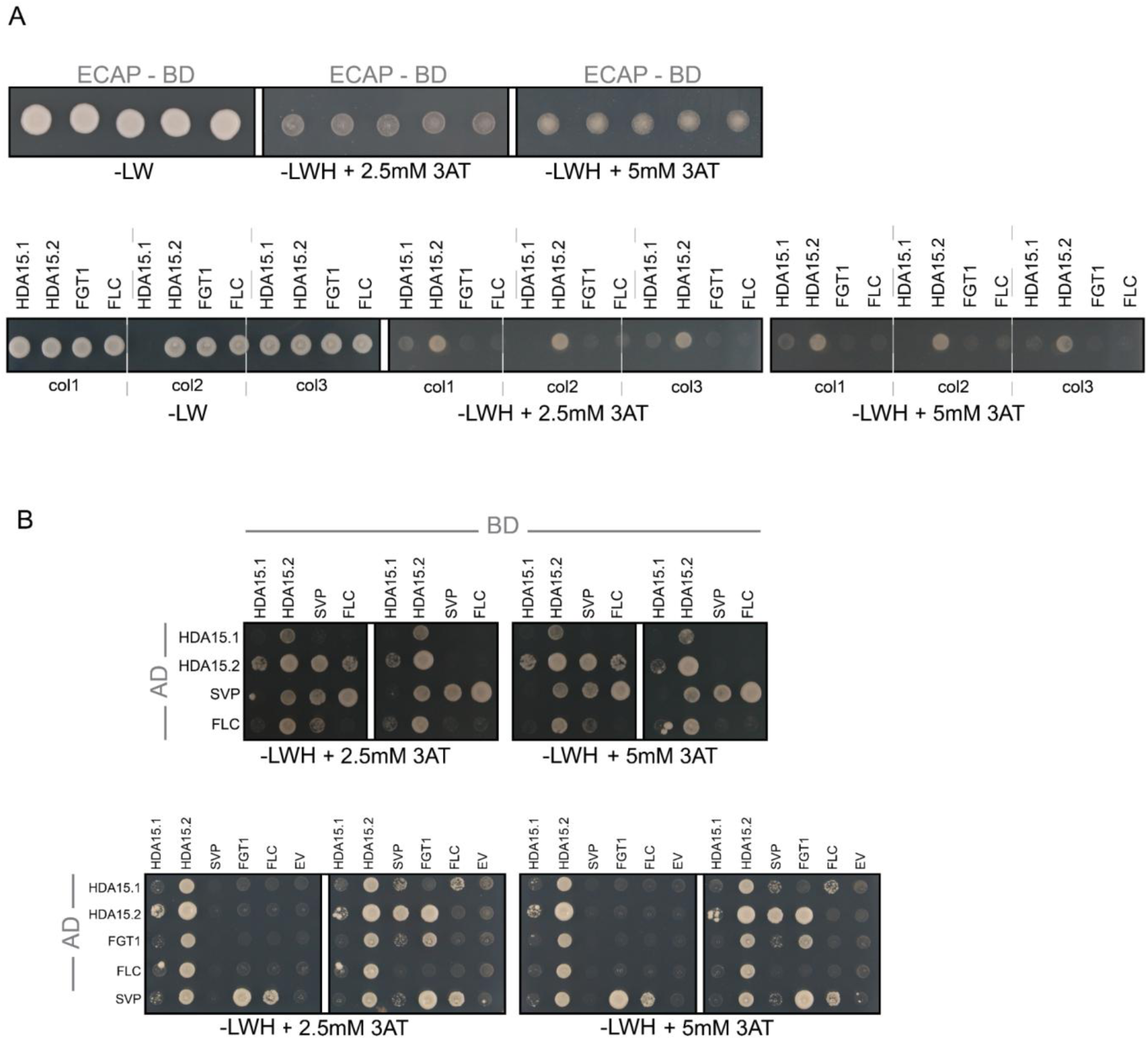
Yeast two-hybrid interaction assays for SVP and candidate interactors identified by co-immunoprecipitation and Mass Spectrometry (IP-MS). A) Autoactivation tests for pBD-GAL4 vectors carrying candidate interactors. For each construct, three independent transformants (col1, 2, 3) were tested. B) Yeast two-hybrid interactions of full-length <u>HDA15</u> splicing variants 1 and 2 and <u>FGT1</u> with <u>SVP</u>. Yeast was transformed with candidate interactors in both the pBD-GAL4 and pAD-GAL4 configurations; positive colonies were selected, and diploid yeast were obtained by mating. pBD-GAL4-EV was used as a negative control. Interactions were tested in triple drop-out medium supplemented with -LWH and -LWHA amino acid solutions.

**Supplemental Fig. 2.**
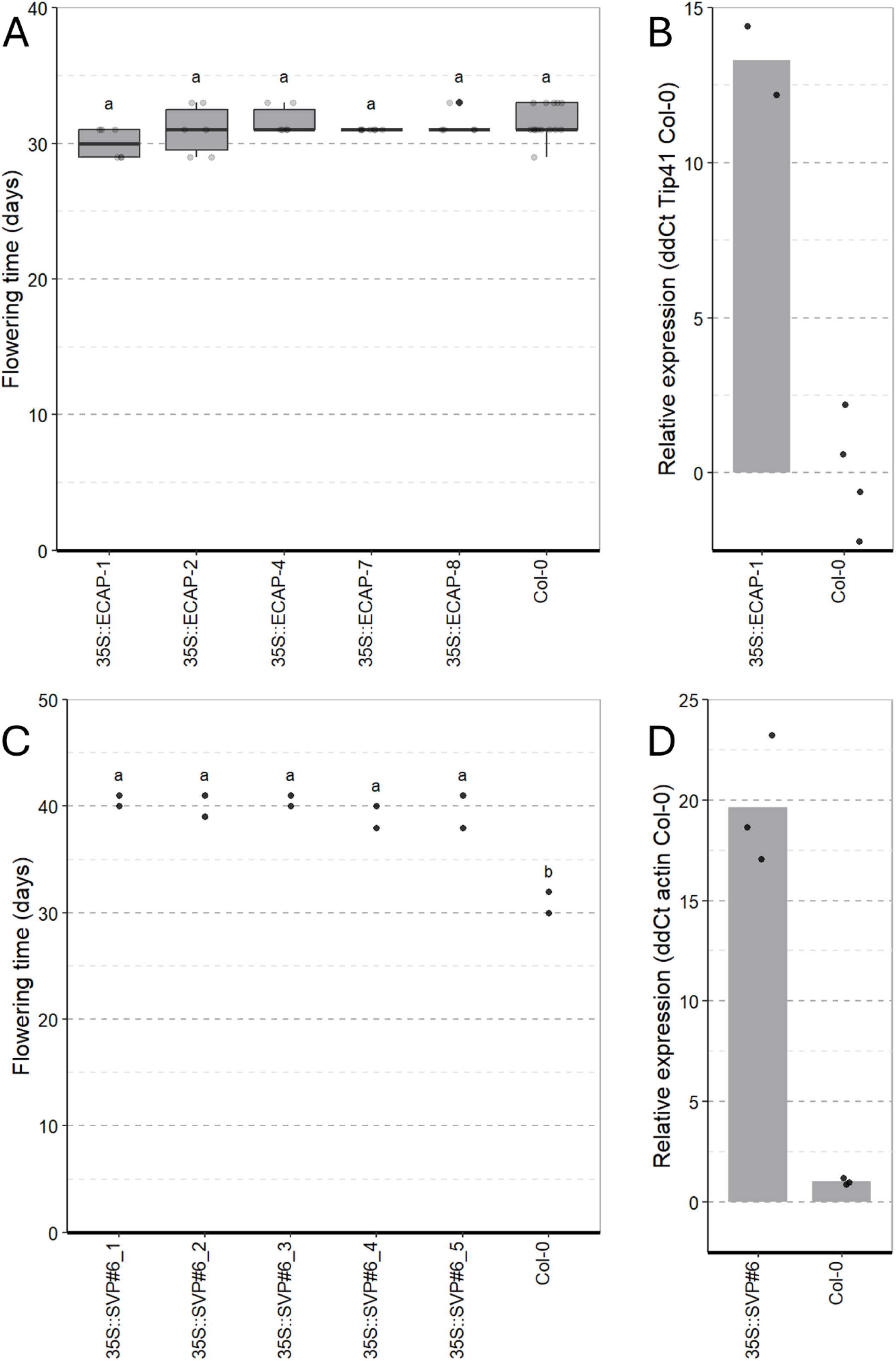
Verification of ECAP and SVP overexpression lines. **A**) Flowering time of five independent transformants for *ECAP* overexpression (35S::ECAP) in days to bolting, compared to Col-0 wild type. **B**) *ECAP* expression level in a representative *ECAP* overexpression line (35S::ECAP#1) compared to wild type. Expression was normalized against *TIP41*. **C**) Flowering time of five progeny populations from the 35S::SVP#6 overexpression line in days to bolting. **D**) *SVP* expression level in the 35S::SVP#6 overexpression line in comparison to the expression level in the Col-0 wild type. Expression was measured in rosette leaves by qRT-PCR and normalized against expression levels of the *TIP41* housekeeping gene.

**Supplemental Fig. 3.**
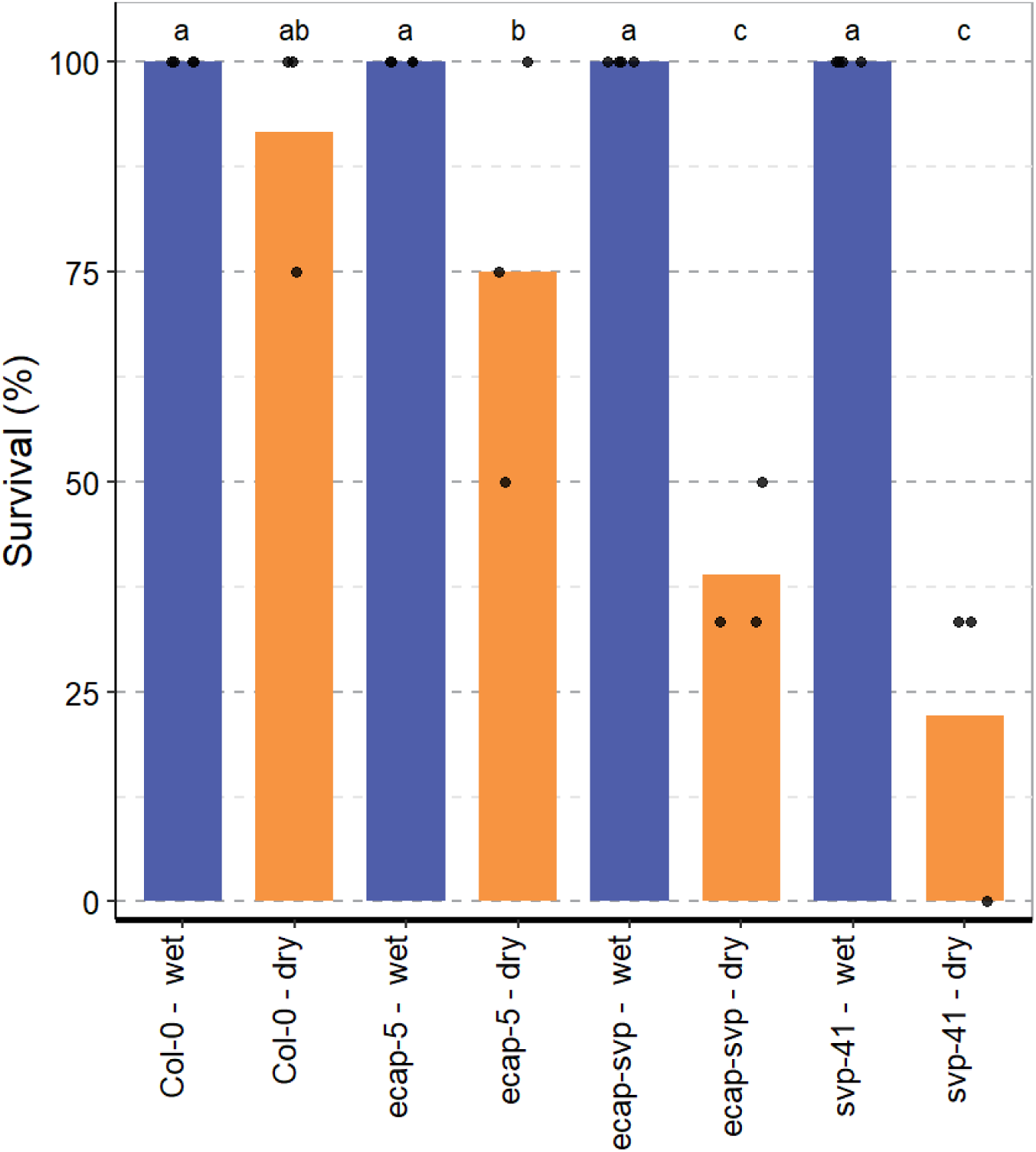
Survival rate of *ecap* and *svp* single and double mutants under severe drought. Plants were grown under well-watered short-day conditions for 28 days, after which water was deprived from half of the plants. Dots represent three replicates of 3 or 4 individual plants. Statistical groups calculated with pairwise t-tests.

